# UniPhase: phasing long-read assemblies with population haplotypes

**DOI:** 10.64898/2026.11.28.769882

**Authors:** Yifei Wang, Zezhen Du, Degui Zhi, Haoyu Cheng

**Affiliations:** Department of Biomedical Informatics and Data Science, Yale School of Medicine, New Haven, CT, 06510, USA

**Keywords:** haplotype phasing, unitigs, dynamic programming, population haplotypes, genome assembly

## Abstract

De novo assembly of human genomes from long reads has become routine. Overlapping reads reveal which nearby alleles lie on the same chromosome copy, but they often leave variants farther apart unconnected. Here we present UniPhase, which uses population haplotypes to phase diploid assemblies without Hi-C or parental sequencing. UniPhase uses unitigs, sequences assembled from overlapping reads, to link variants. A dynamic program infers local haplotypes by scoring their agreement with the unitigs and their similarity to haplotypes in a reference panel. SHAPEIT4 then uses the reference panel to orient the resulting phase blocks, and the phased variants guide read assignment for haplotype-resolved assembly. On the 22 autosomes of HG002, molecular phasing with UniPhase took 0.0093 CPU-hours from a prepared HiFi unitig matrix, compared with 1.60 CPU-hours for phasing from aligned reads. Across four PacBio HiFi and Oxford Nanopore datasets from HG002 and HG005, adding population scaffolding to unitig-only phasing increased assembly phased-block N50 by a factor of 2.6 to 4.3. UniPhase is available at https://github.com/wangyf1125/UniPhase.

## 1. Introduction

De novo assembly of human genomes from long reads has become routine, but phasing distant variants remains difficult. Reads that overlap at heterozygous sites can establish which alleles lie on the same chromosome copy, forming a phase block. Two blocks can each be phased correctly, yet the reads may not show which haplotypes belong together across them. Parental genotypes or Hi-C contacts can help resolve this ambiguity (Cheng et al., 2021, 2022). When neither is available, a population reference panel can help orient the blocks by showing which alleles tend to occur together.

Read-based methods such as WhatsHap and HapCUT2 infer phase from alleles observed together on individual reads (Patterson et al., 2015; Edge et al., 2017). At high coverage, many reads support the same connection. This redundancy is costly for exact minimum error correction: the number of read assignments to consider grows exponentially with the number of fragments spanning a variant (Patterson et al., 2015). An assembly provides a more compact representation. A unitig, the sequence of an unbranched path through the assembly graph, can represent a connection supported by many reads and can link variants farther apart than any one of those reads spans. This makes unitigs a natural input for phasing (Cheng et al., 2021).

A population panel provides information that the assembly alone does not: it records which combinations of alleles occur together on other chromosomes. This information can help at two stages. Within an assembly component, two possible haplotype assignments may fit the unitigs nearly equally well, yet one may better match the reference haplotypes. Across components, a reference haplotype that matches variants on both sides of a gap can help orient two blocks that no unitig connects. Hap-seq used the first principle to infer phase jointly from reads and reference haplotypes (He et al., 2013); SHAPEIT4 can use the second to scaffold phase blocks (Delaneau et al., 2019). These are distinct tasks: one changes the phase inferred *within* a block, while the other establishes phase *between* blocks. Hap-seq was designed for short reads, and neither method uses assembly unitigs as phasing fragments. It is also unclear how much each task contributes to a phased assembly.

Here we present UniPhase, which uses hifiasm unitigs and population haplotypes to phase diploid assemblies. UniPhase first infers local haplotypes with a dynamic program that weighs disagreement with unitig alleles against the cost of copying segments from reference haplotypes. SHAPEIT4 then orients the resulting blocks, and UniPhase uses the phased variants to assign the original reads for haplotype-guided assembly. We evaluated local inference and block scaffolding separately on PacBio HiFi and Oxford Nanopore data from HG002 and HG005, measuring both SNP phasing accuracy and the length of correctly phased sequence in the final assemblies. Population scaffolding increased assembly phased-block N50 by 2.6- to 4.3-fold in all four datasets, whereas joint inference reduced local SNP phasing error in three of the four.

## 2. Methods

### 2.1. From reads to phased assemblies

UniPhase takes long reads from one individual, a reference genome and a phased population panel. It assembles the reads, calls heterozygous SNPs and records which alleles each unitig carries (Fig. 1). The resulting matrix can be phased using unitigs alone (M) or jointly with the panel (P, population pre-hoc). Either output can be passed to SHAPEIT4 for population post-hoc scaffolding (M+S or P+S). The phased SNPs are used to assign reads for a second, haplotype-guided assembly. We used the same reads, initial assembly, target SNPs, observation weights and read-assignment procedure in all four configurations.

**Figure 1.**
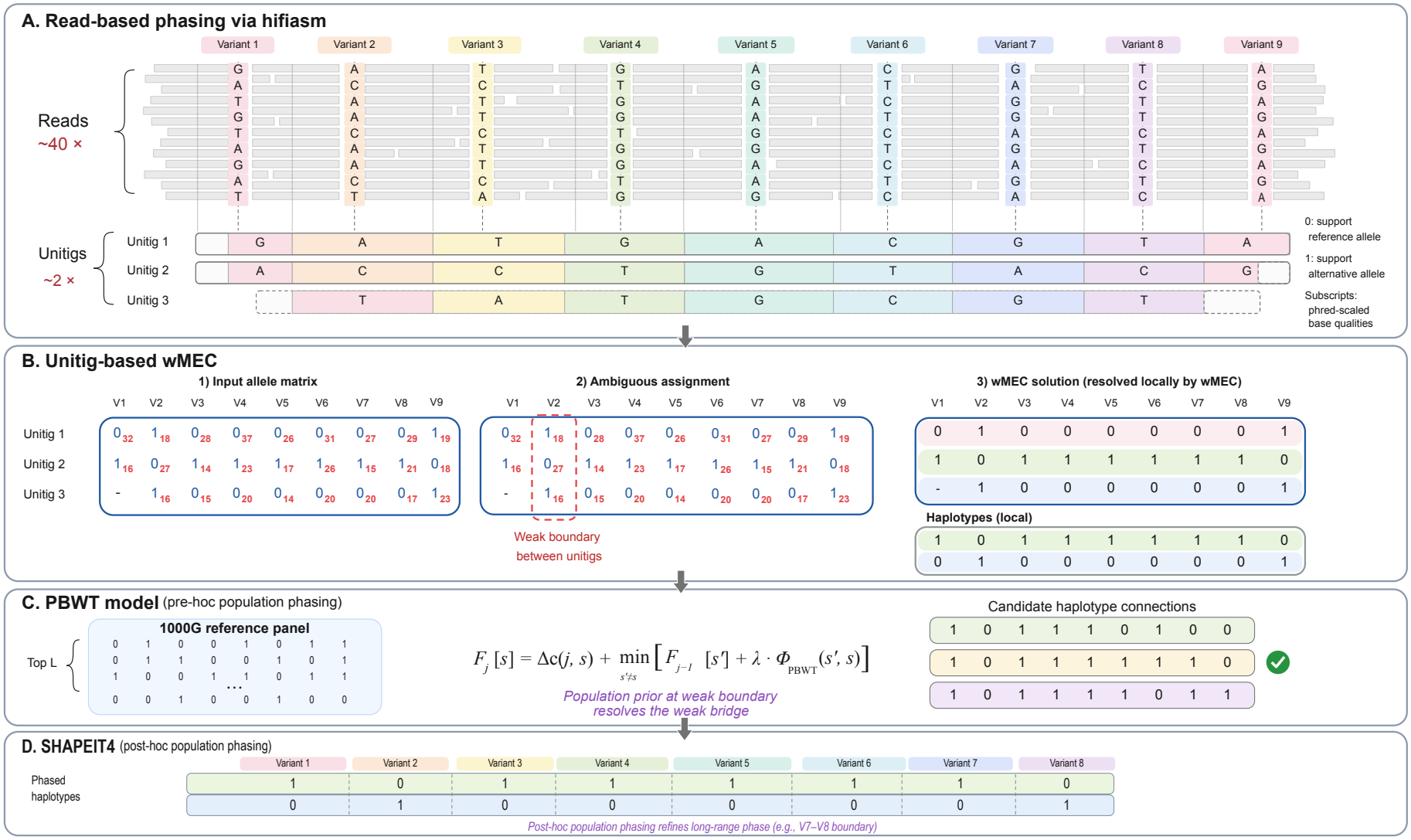
Phasing long reads with UniPhase. (A) Overlapping reads supply unitig sequences and their alleles. (B) Unitigs link alleles within local phase blocks. (C) Reference haplotypes can influence the local assignments during joint inference. (D) SHAPEIT4 orients the resulting blocks.

### 2.2. Unitig construction and allele observations

We ran hifiasm 0.25.0-r726 on each individual’s reads, using `--ont` for nanopore data (Cheng et al., 2021, 2026). The assembly provides both the sites to phase and the fragments that connect them. To identify the sites, we ran dipcall on the paired haplotype contigs (`bp.hap1.p_ctg` and `bp.hap2.p_ctg`) against GRCh38. We removed non-ACGT alleles before normalization and retained biallelic heterozygous SNPs. To obtain the fragments, we aligned primary unitigs (`bp.p_utg.gfa`) to GRCh38 with minimap2 `asm20`. In the resulting matrix, each row represents a unitig and each column a SNP. A primary alignment with mapping quality at least 20 supplies a reference or alternate allele at the sites it covers.

We retained unitigs with observations at two or more sites. A greedy covering procedure selects unitigs by the number of newly covered sites, total sites covered and minimum observation quality, penalizes gaps, then adds bridging unitigs up to a maximum active depth of 15. We used alignments of the original reads to the unitigs to assign a weight *w*_*uj*_ to each retained observation. The weight ranges from 0.5 to 1 according to mean base quality and distance from the fragment end. A site without eligible reads receives weight 0.5 (Supplementary Methods).

### 2.3. Molecular phasing

A unitig carrying the reference allele at one SNP and the alternate allele at another places both observations on the same haplotype. Other unitigs may disagree. Weighted minimum error correction (wMEC) chooses the assignments with the smallest total weight of disagreements. At variant *j*, partition *s* assigns each active unitig *u* to haplotype *π*_*s*_(*u*). A unitig is active from its first to its last observation.

Let *x*_*uj*_ be its observed allele and let *a* be the allele on haplotype 0. At a heterozygous biallelic SNP, *h*_0*j*_ (*a*) = *a* and *h*_1*j*_ (*a*) = 1 *−a*. The local cost and minimum cumulative cost are

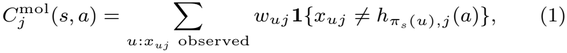

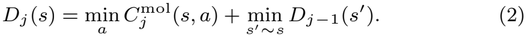

The algorithm scans SNPs in reference order. At the first SNP each partition receives its local cost. At each subsequent SNP, a unitig spanning both columns keeps its assignment, a newly active unitig may join either haplotype, and a unitig ending at the previous column leaves the state. We enumerate assignments in Gray-code order and group predecessors by their assignments on shared unitigs. For *n* columns of maximum active depth *d*, this requires *O*(*n*2^*d*^) state updates with polynomial bookkeeping in *d* and *O*(*n*2^*d*^) backtrace storage. Backtrace gives the allele orientation at each resolved SNP. Ties remain unphased, and disconnected sets of unitigs receive independent phase sets (PS).

### 2.4. Choosing local phase with a population panel

The molecular solution supplies a first estimate of each haplotype. UniPhase uses these two sequences to find candidate reference haplotypes, called donors, with the positional Burrows–Wheeler transform (PBWT) (Durbin, 2014). It queries the molecular haplotype and its complement in windows of 100 target sites, keeping unresolved alleles missing and requiring at least 20 resolved markers per window. Greedy selection by normalized coverage of both queries retains at most *K* = 32 donors per molecular component. Every competing phase assignment uses this same pool. Components with fewer than two candidates or fewer than 20 common informative markers retain their molecular phase.

A matching donor can support a stretch of alleles on one target haplotype. The best-matching donor may change further along the chromosome. UniPhase therefore tracks both the donor identity and the unitig assignment at each site.

At each SNP, the joint state *y* = (*s, a, z*_0_, *z*_1_) records the unitig assignments, allele orientation and donor for each haplotype. The algorithm minimizes the sum of molecular disagreement, weighted donor mismatch (*λE*_*j*_) and weighted donor switching cost (*λT*_*j*_):

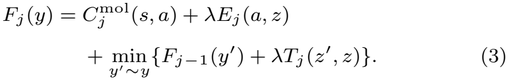

At an informative marker, *E*_*j*_ sums *−*log(1*−ϵ*) for donor matches and *−*log *ϵ* for mismatches across the two target haplotypes. Each marker contributes once. Unphased heterozygous and partially missing panel genotypes do not define ordered haplotypes. A marker missing in any retained donor contributes molecular cost only; donor identity is carried across it. Explicit panel PS discontinuities reset copying at the next informative marker.

For physical separation *d*_*j*_ between informative markers, the Li–Stephens-inspired transition (Li and Stephens, 2003) is

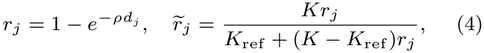

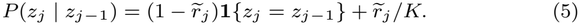

*T*_*j*_ sums two negative log probabilities; initialization and reset use uniform donors. We use *λ* = 0.2, *ϵ* = 0.01, *ρ* = 10^*−*8^ per base and *K*_ref_ = 16. *K*_ref_ calibrates candidate-capacity dependence, not the full reference-panel size. This empirical physical-distance rule differs from the genetic-map HMM used in scaffolding.

The zero-regret allele constraint is

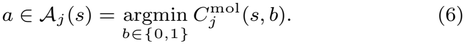

For a given partition, the search retains both allele orientations when they tie and otherwise retains the cheaper one. The panel can favor another partition with a higher total molecular cost. Backtrace gives the minimum-cost path over the retained states and donors. The relative-phase output rule compares the best costs for the two possible relative orientations and refines the molecular PS at ties within 10^*−*8^. Supplementary Table S6 compares SNP accuracy under alternative output rules. Setting *λ* = 0 invokes the molecular solver.

### 2.5. Population scaffolding

Pre-hoc uses the 3,202-sample high-coverage 1000 Genomes panel (Byrska-Bishop et al., 2022); post-hoc uses the separately indexed 2,548-sample GRCh38 panel (20181129 phased release) and b38 genetic maps. Panel files, membership and commands are recorded in the source manifest. Target and parental aliases are checked against inference panels.

SHAPEIT4 orients the molecular phase sets against the panel using a genetic map. We ran the study build of SHAPEIT4 4.2.2 per chromosome with one thread, seed 41, `--sequencing` and `--use-PS 0.0001`. This build masks transitions that violate the input phase sets across adjacent internal segments. It writes the inferred genotypes with the input phase-set identifiers. We used the inferred chromosome orientation for long-range comparisons. Across all four datasets, only two tested within-block SNP pairs changed orientation; both were in HG005 HiFi and lacked a phase-set anchor in the intervening segments.

### 2.6. Read assignment and guided assembly

We used WhatsHap haplotag to assign reads to the inferred haplotypes. For each reference-aligned read, haplotag sums the qualities of alleles matching each haplotype within a phase set. If the read spans several phase sets, it uses the one with the highest haplotype-support score. A nonzero score difference assigns the read to the better-supported haplotype. Tied and uninformative reads remain unassigned, and read names with conflicting assignments are removed from both lists. We disabled linked-read propagation.

We pooled the two read lists across phase sets and supplied them to hifiasm with `-3`, `-4` and `--trio-dual`. Hifiasm reused the initial assembly’s error-correction and overlap caches and retained all original reads, including unassigned reads. For M and P, each phase set has its own H1/H2 orientation. For M+S and P+S, assignments use the chromosome orientation inferred by SHAPEIT4.

### 2.7. Datasets and evaluation

We evaluated two individuals and two technologies: HG002 and HG005 PacBio HiFi and ONT whole-genome sequencing. HiFi yields correspond to approximately 48.5-fold coverage; HG002 ONT standard and HG005 ONT SUP yield 49.6-fold and 57.5-fold coverage, using a 3.1-Gb denominator. SUP denotes the basecalling model, not read length (Supplementary Table S1).

HG002 SNP evaluation uses GIAB/NIST GRCh38 v5.0q draft and its BED, derived from T2T-HG002 Q100 v1.1 (Genome in a Bottle Consortium and National Institute of Standards and Technology, 2026). HG005 uses explicit, allele-matched child and parental genotypes with unique Mendelian phase. Absent parental records supply no label. Local comparisons fix compatible phased heterozygous SNPs and refine truth/query PS intersections. Switch errors use consecutive retained SNP pairs; Hamming errors use SNPs, aligning orientation separately within each refined block. Own-scope results and fixed-endpoint event fates have distinct denominators. WhatsHap independently checks local counts.

We selected SNP pairs from the benchmark before examining method outputs. For each left SNP and distance interval [*d*, 10*d*), with *d* from 1 kb to 10 Mb in tenfold steps, we selected the first SNP at least *d* bases to its right in the same truth phase frame, if it fell within the interval. Coverage is the fraction of selected benchmark pairs for which a method reported relative phase. Conditional accuracy is the fraction of those calls that agreed with the benchmark. Missing, unphased and disconnected pairs reduce coverage.

We evaluated assemblies using parental k-mers with yak `trioeval -e` and Merqury (Rhie et al., 2020). Yak switch and Hamming rates pool counts across both haplotypes. Assembly phased-block N50 is the block length at which blocks of that length or longer account for half the total phased-block length. PB-NG50 uses half the 3.1-Gb haploid genome size as its threshold. Diploid completeness measures k-mer recovery across both assemblies. We assessed SNP phase across 273 autosomal CMRG v1.00 genes (Wagner et al., 2022) and evaluated gene-body assembly continuity separately against Q100. CPU-hours sum user and system time. Peak RSS measures memory use.

## 3. Results

### 3.1. Population scaffolding increases assembly phase continuity

We first asked whether orienting molecular blocks with SHAPEIT4 produced longer phased stretches in the final assemblies. Across four datasets, scaffolding raised assembly phased-block N50 by 2.6- to 4.3-fold (Fig. 2; Table 1). In HG002 HiFi the two haplotypes increased from 1.31 and 1.34 Mb to 5.52 and 5.77 Mb, while pooled yak Hamming error fell from 22.18% to 19.87%. HG005 HiFi showed a similar increase, from 0.98 Mb on both haplotypes to 3.62 Mb on both. On nanopore data the scaffolded assemblies reached 6.54/6.70 Mb in HG002 and 6.97/7.17 Mb in HG005.

**Table 1.** Assembly accuracy and continuity. SE/HE are pooled yak percentages, not SNP rates. PB values give H1/H2; completeness is diploid Merqury k-mer recovery. Molecular, pre-hoc, post-hoc and pre + post correspond to M, P, M+S and P+S. ^*\**^Hi-C supplies additional evidence. Evaluators and parental databases are matched within each dataset.

| Dataset | Configuration | SE (%) | HE (%) | PB-N50 (Mb) | PB-NG50 (Mb) | Complete (%) |
|---|---|---|---|---|---|---|
| HG002 HiFi | Hifiasm dual | 0.9577 | 24.4871 | 1.24/1.28 | 1.07/1.16 | 99.803 |
| HG002 HiFi | Hifiasm Hi-C<sup>*</sup> | 0.8672 | 1.5025 | 32.47/34.41 | 27.58/34.41 | 99.804 |
| HG002 HiFi | Molecular | 0.8926 | 22.1775 | 1.31/1.34 | 1.19/1.23 | 99.804 |
| HG002 HiFi | Pre-hoc | 0.8931 | 21.8933 | 1.32/1.33 | 1.21/1.21 | 99.804 |
| HG002 HiFi | Post-hoc | 0.8186 | 19.8654 | 5.52/5.77 | 5.25/5.35 | 99.804 |
| HG002 HiFi | Pre + post | 0.8168 | 18.5562 | 5.94/5.67 | 5.48/5.34 | 99.804 |
| HG002 ONT standard | Molecular | 1.7949 | 23.2332 | 2.48/2.44 | 2.24/2.14 | 99.806 |
| HG002 ONT standard | Pre-hoc | 1.7982 | 22.4835 | 2.46/2.45 | 2.29/2.26 | 99.806 |
| HG002 ONT standard | Post-hoc | 1.7521 | 22.1787 | 6.54/6.70 | 6.27/6.20 | 99.807 |
| HG002 ONT standard | Pre + post | 1.7315 | 20.6540 | 7.14/7.58 | 6.84/7.22 | 99.807 |
| HG005 HiFi | Molecular | 0.6042 | 22.3067 | 0.98/0.98 | 0.87/0.86 | 99.398 |
| HG005 HiFi | Pre-hoc | 0.6050 | 22.3889 | 1.00/0.97 | 0.88/0.85 | 99.398 |
| HG005 HiFi | Post-hoc | 0.4269 | 19.3485 | 3.62/3.62 | 3.40/3.39 | 99.398 |
| HG005 HiFi | Pre + post | 0.4300 | 19.1134 | 3.66/3.69 | 3.52/3.51 | 99.398 |
| HG005 ONT SUP | Molecular | 1.1608 | 20.8399 | 2.65/2.58 | 2.45/2.37 | 99.392 |
| HG005 ONT SUP | Pre-hoc | 1.1594 | 21.3039 | 2.66/2.60 | 2.42/2.38 | 99.392 |
| HG005 ONT SUP | Post-hoc | 1.1419 | 18.8735 | 6.97/7.17 | 6.75/6.65 | 99.393 |
| HG005 ONT SUP | Pre + post | 1.1498 | 19.6414 | 6.72/6.61 | 6.61/6.21 | 99.393 |

**Figure 2.**
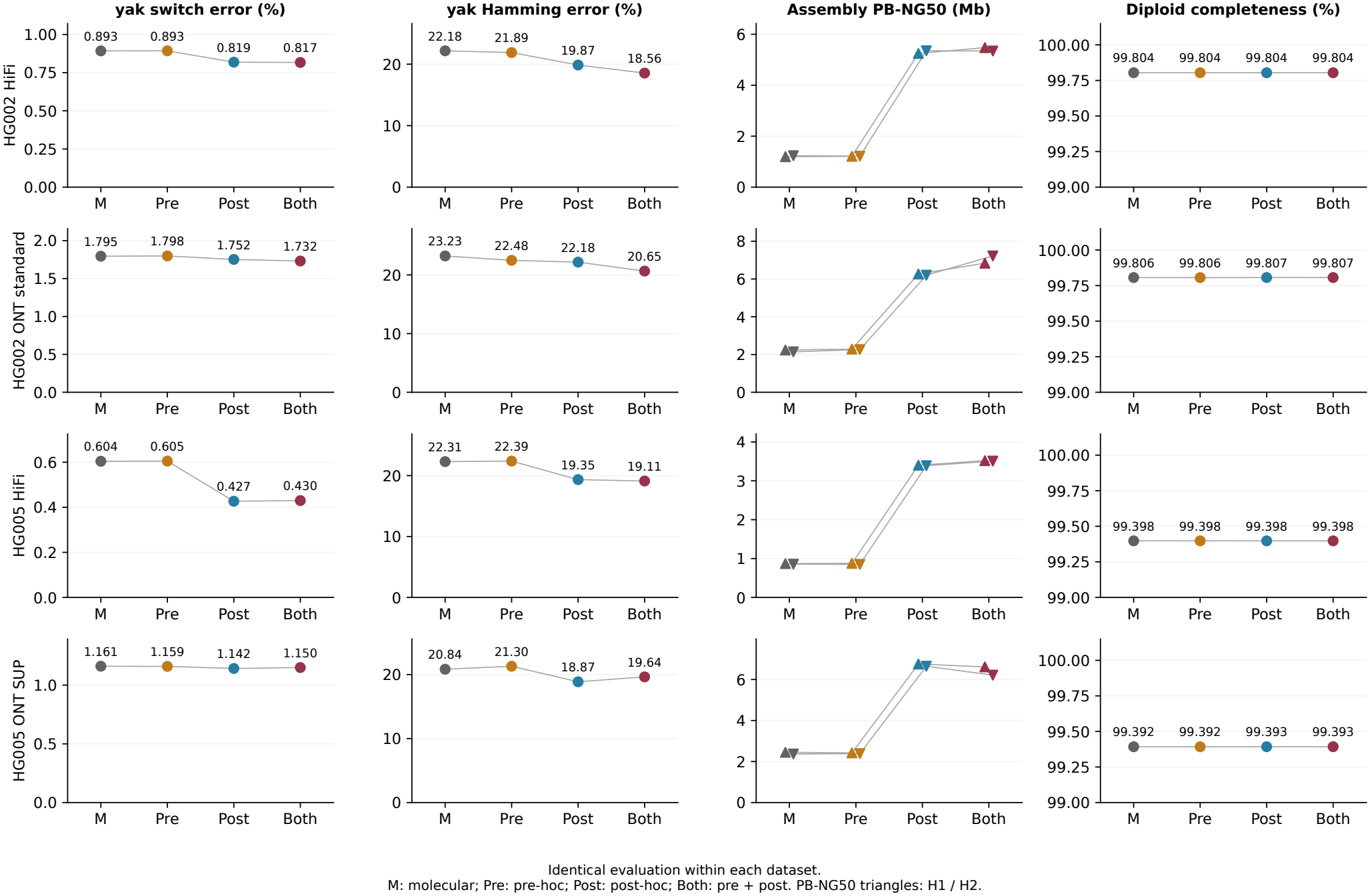
Assembly performance across four datasets. Points show matched inference configurations; PB-NG50 triangles distinguish H1/H2. Lines connect configurations, not biological replicates. Complete counts and denominators accompany Table 1.

Parental 31-mers show how much sequence from each parental haplotype a contig carries (Fig. 3), following Cheng et al. (2022). Contigs near an axis carry mostly markers from one parent. Adding pre-hoc inference before scaffolding further lowered assembly Hamming error in three datasets, with the largest absolute reduction in HG002 ONT (22.18% to 20.65%). Supplementary Figures S1 and S2 show the full scatter plot and phased-block NGx curves.

**Figure 3.**
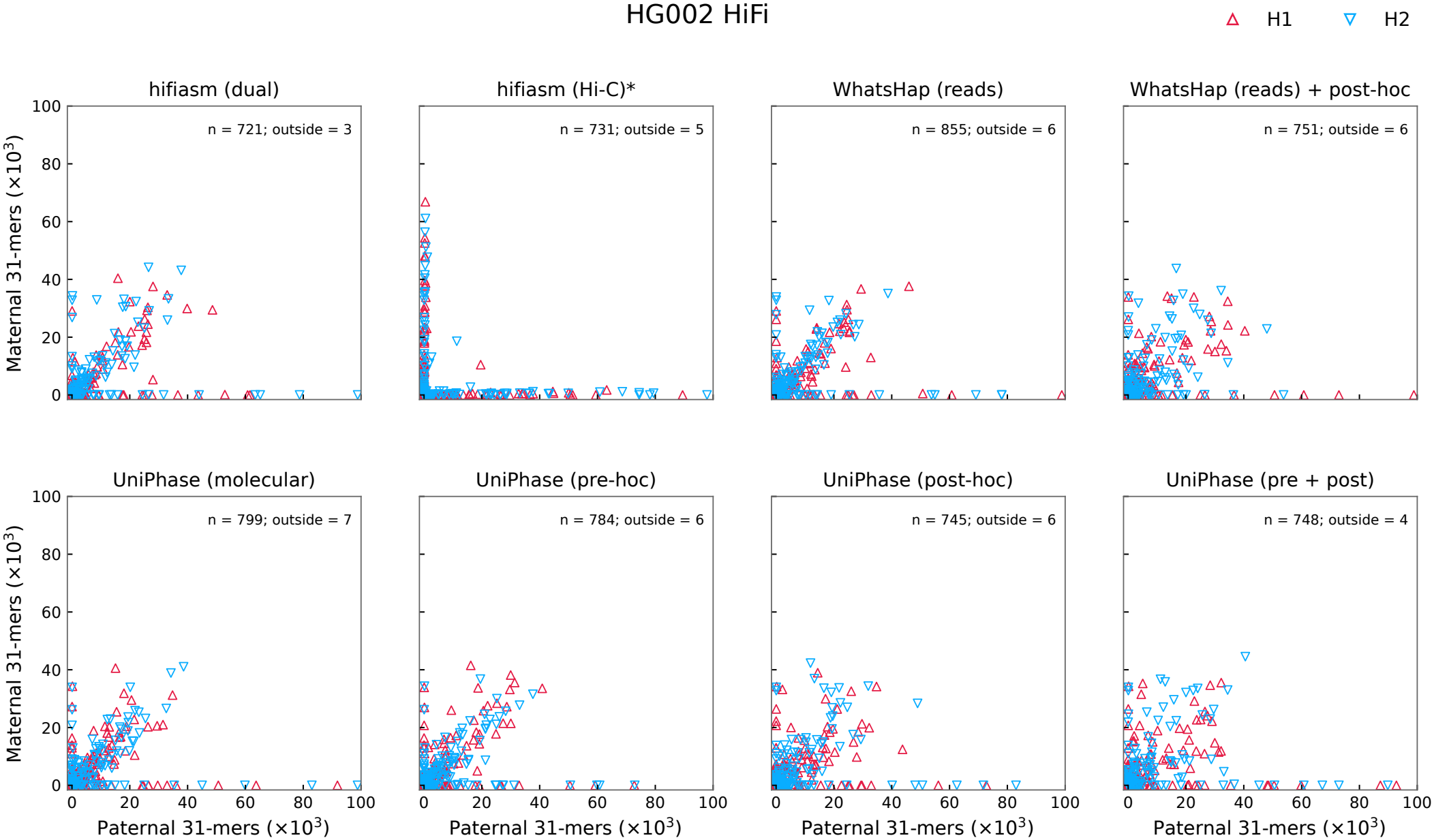
Parental 31-mer composition of HG002 HiFi contigs. Each triangle represents a contig; axes give paternal- and maternal-specific counts from yak using shared parental Illumina databases. Red upward and blue downward triangles identify the H1 and H2 assembly files, not parental origin. All panels use the same scale; *n* counts all contigs and “outside” counts those beyond the displayed range. Supplementary Fig. S1 shows every point. The Hi-C control uses additional Hi-C reads.

### 3.2. Unitigs reduce the molecular phasing workload

Across 22 autosomes, median active depth was two unitigs in all four datasets, versus 49–57 reads before fragment selection and 15 reads after selection (Fig. 4A). The unitig 95th percentile was two or three. HG002 HiFi contained 31,843 informative unitig fragments versus 6,287,515 read fragments; their median observed SNP spans were 38.1 kb and 12.7 kb, respectively. Unitigs therefore reduced overlapping fragment multiplicity while extending typical variant connections.

**Figure 4.**
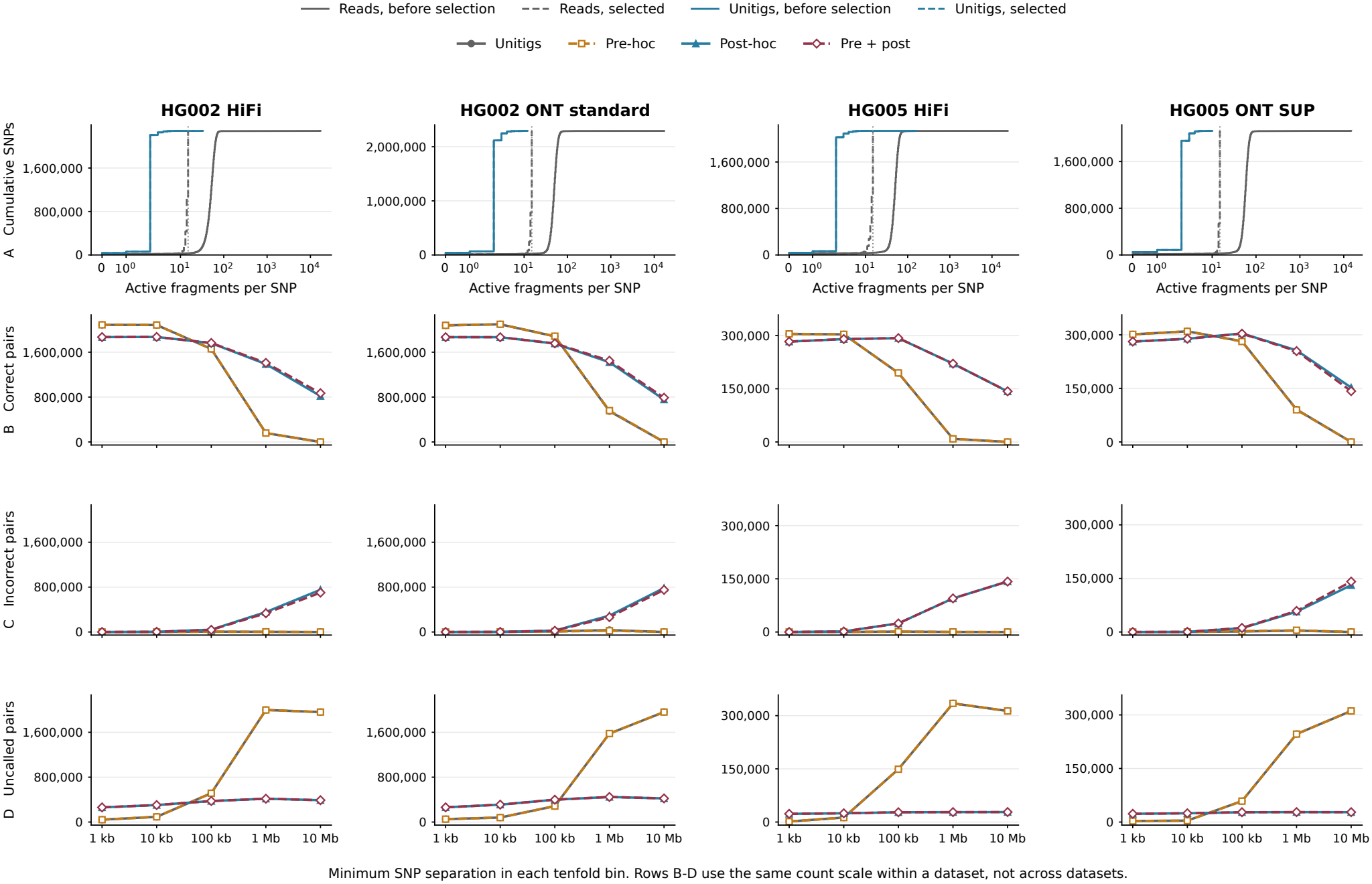
Fragment depth and SNP pair phasing by distance. (A) Number of target SNPs covered by at most the indicated number of reads or unitigs, before and after fragment selection. The dotted line marks the selection limit of 15 fragments. (B–D) Within each dataset, all four methods are evaluated on the same benchmark SNP pairs. Each pair is counted once per method: its relative phase agrees with the benchmark (B), disagrees (C), or is undetermined (D). Distance labels give the start of each interval; for example, 1 Mb denotes pairs at least 1 Mb but less than 10 Mb apart.

Table 2 compares elapsed time and CPU consumption for phasing. On HG002 HiFi, changing the input to WhatsHap from aligned reads to a prepared unitig matrix reduced elapsed time from 96.49 to 0.48 minutes. Molecular UniPhase took 0.57 minutes on the unitig matrix. Joint inference took 74.10 minutes because it also searched over pairs of panel donors. Input preparation accounts for much of the workflow cost (Supplementary Table S10).

**Table 2.** Phasing time across 22 autosomes. Each method received 32 CPUs and 256 GiB. Wall gives elapsed minutes summed across chromosome commands. CPU-h gives actual user plus system time. Read-based WhatsHap includes allele extraction from aligned reads. Unitig methods start from the prepared mean-quality matrix. Supplementary Table S4 gives the weighting controls and peak memory.

|  | WhatsHap reads |  | WhatsHap unitigs |  | UniPhase molecular |  | UniPhase joint |  |
| Dataset | Wall | CPU-h | Wall | CPU-h | Wall | CPU-h | Wall | CPU-h |
|---|---|---|---|---|---|---|---|---|
| HG002 HiFi | 96.49 | 1.5994 | 0.48 | 0.0070 | 0.57 | 0.0093 | 74.10 | 1.2293 |
| HG002 ONT standard | 106.49 | 1.7648 | 0.51 | 0.0073 | 0.60 | 0.0098 | 140.55 | 2.3315 |
| HG005 HiFi | 94.50 | 1.5666 | 0.54 | 0.0076 | 0.56 | 0.0090 | 281.60 | 4.6715 |
| HG005 ONT SUP | 120.16 | 1.9929 | 0.53 | 0.0075 | 0.62 | 0.0101 | 192.23 | 3.1920 |

With the same unitig observations and weights, molecular UniPhase and WhatsHap agreed in all 88 solver checks. With reads as input, WhatsHap achieved lower local Hamming error in three datasets. Supplementary Tables S4 and S5 give the weighting controls and paired comparisons.

### 3.3. Effects of joint inference on local phasing accuracy

With identical targets and weights, joint inference reduced SNP Hamming error within common refined phase sets from 0.5217% to 0.3820% in HG002 HiFi, 1.8633% to 1.3172% in HG002 ONT, and 0.3403% to 0.2639% in HG005 HiFi. In HG005 ONT SUP, the error increased from 1.0380% to 1.6371%. Switch counts changed from 417 to 405, 690 to 659, 53 to 42, and 87 to 125, respectively. Fixed-endpoint classifications distinguish repairs, introduced errors and lost assessability (Supplementary Table S3); they need not sum to own-scope totals when retained SNP adjacency sets differ.

On HG005 ONT SUP, the panel sometimes favored a different phase because it allowed longer copying from the same donor. Reoptimizing complete components with each relative phase fixed identified this mechanism in both introduced and repaired switches (Supplementary Methods).

### 3.4. Phasing accuracy across genomic distances

Scaffolding connected more benchmark SNP pairs 1–10 Mb apart in all four datasets (Fig. 4D). In HG002 HiFi, unitigs alone connected 7.50% of the 2,159,476 pairs; SHAPEIT4 scaffolding increased this to 80.74%. Adding pre-hoc inference before scaffolding left the number of connected pairs unchanged but increased the number phased correctly from 1,388,016 to 1,410,009, a gain of 21,993 pairs (Fig. 4B,C). At 10–100 Mb, only the scaffolded methods connected any pairs; 49.1–55.3% of those connections agreed with the benchmark across the four datasets.

### 3.5. Phase connections across medically relevant loci

We examined whether scaffolding resolved the relative phase of variants in 273 medically relevant genes. In HG002 HiFi, 224 genes contained at least two benchmark SNPs. Molecular and scaffolded phase could be evaluated in 202 and 196 genes, respectively. Scaffolding correctly phased 27 previously unassessable SNP pairs within genes. Fifteen of these pairs crossed a molecular block boundary, across 12 genes. Conversely, 1,372 previously assessable pairs lacked at least one SNP in the scaffolded output (Supplementary Table S8).

At the neighboring genes *SNTG2* and *TPO*, molecular phasing produced three internally correct blocks. Scaffolding oriented all three correctly relative to each other, connecting two previously unresolved boundaries across an interval with 823 of 874 benchmark SNPs retained. At *FXN* and *TJP2*, it connected two blocks spanning 313 of 329 benchmark SNPs (Fig. 5a,b).

**Figure 5.**
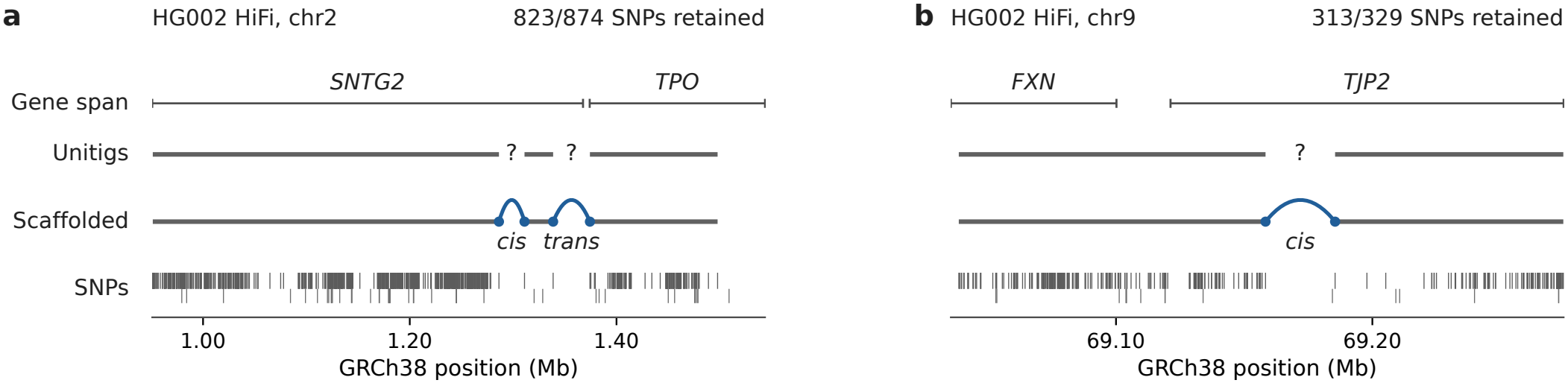
Relative phase across medically relevant loci. (a,b) Two HG002 HiFi intervals. A question mark separates blocks whose relative phase the unitigs did not resolve. Each blue arc joins the flanking SNPs after population scaffolding. Their alternate alleles lie on the same (*cis*) or opposite (*trans*) chromosome copies, as in the benchmark. Ticks above and below the SNP track mark retained and excluded benchmark sites, respectively.

## 4. Discussion

Population haplotypes were most useful where the unitigs resolved local phase but left the orientation of neighboring blocks unknown. Scaffolding the molecular solution increased assembly phased-block N50 in all four datasets. At the neighboring genes *SNTG2* and *TPO*, for example, all three molecular blocks were already internally correct. The gain came from placing them in the correct orientation relative to one another. This effect did not extend uniformly across a chromosome: among benchmark SNP pairs 10–100 Mb apart that the scaffolded methods connected, only about half were phased correctly. Unitigs reduce the cost of molecular phasing because many overlapping reads can support the same connection. Exact wMEC considers the assignments of all fragments active at a SNP. Replacing reads with unitigs reduced the median number of active fragments to two in all four datasets. On the prepared HG002 HiFi unitig matrix, both WhatsHap and UniPhase completed molecular phasing across the autosomes in under a minute. The saving comes from the smaller input to the solver; preparing the matrix and searching over pairs of population donors are separate costs.

Within a molecular block, the panel answers a different question: which of two local assignments better matches the reference haplotypes? Joint inference reduced local SNP Hamming error in three datasets but increased it in HG005 ONT SUP. In that dataset, continuing to copy the same donor favored both correct and incorrect changes. A low copying cost alone therefore does not identify a reliable phase change. A next step is to estimate how strongly the underlying reads support each disputed unitig connection, then test whether the panel favors the same orientation across alternative donors.

## Supporting information

Supplementary methods and results

## Availability and implementation

Source code, installation instructions, example datasets and reproducible benchmark commands are available at https://github.com/wangyf1125/UniPhase.

## Author contributions

Yifei Wang developed the methodology, implemented the software and drafted the manuscript. Degui Zhi contributed to methodological development. Haoyu Cheng and Zezhen Du contributed to methodological development, drafted the manuscript and supervised the work.

## References

M. Byrska-Bishop et al. High-coverage whole-genome sequencing of the expanded 1000 Genomes Project cohort including 602 trios. Cell, 185(18):3426–3440.e19, 2022. doi: 10.1016/j.cell. 2022.08.004.

H. Cheng, G. T. Concepcion, X. Feng, H. Zhang, and H. Li. Haplotype-resolved de novo assembly using phased assembly graphs with hifiasm. Nature Methods, 18:170–175, 2021. doi: 10.1038/s41592-020-01056-5.

H. Cheng, E. D. Jarvis, O. Fedrigo, K.-P. Koepfli, L. Urban, N. J. Gemmell, and H. Li. Haplotype-resolved assembly of diploid genomes without parental data. Nature Biotechnology, 40: 1332–1335, 2022. doi: 10.1038/s41587-022-01261-x.

H. Cheng, H. Qu, S. McKenzie, K. R. Lawrence, R. Windsor, M. Vella, P. J. Park, and H. Li. Efficient near-telomere-to-telomere assembly of nanopore simplex reads. Nature, 655: 166–173, 2026. doi: 10.1038/s41586-026-10105-6.

O. Delaneau, J.-F. Zagury, M. R. Robinson, J. L. Marchini, and E. T. Dermitzakis. Accurate, scalable and integrative haplotype estimation. Nature Communications, 10:5436, 2019. doi: 10.1038/s41467-019-13225-y.

R. Durbin. Efficient haplotype matching and storage using the positional Burrows–Wheeler transform (PBWT). Bioinformatics, 30(9):1266–1272, 2014. doi: 10.1093/bioinformatics/btu014.

P. Edge, V. Bafna, and V. Bansal. HapCUT2: robust and accurate haplotype assembly for diverse sequencing technologies. Genome Research, 27(5):801–812, 2017. doi: 10.1101/gr.213462.116.

Genome in a Bottle Consortium and National Institute of Standards and Technology. HG002 GRCh38 v5.0q assembly-based variant benchmark draft. Official benchmark VCF, benchmark BED and accompanying README, 2026. URL https://ftp-trace.ncbi.nlm.nih.gov/ReferenceSamples/giab/release/AshkenazimTrio/HG002_NA24385_son/v5.0q/. Based on T2T-HG002 Q100 v1.1; evaluated as a draft resource, accessed 11 October 2026.

D. He, B. Han, and E. Eskin. Hap-seq: An optimal algorithm for haplotype phasing with imputation using sequencing data. Journal of Computational Biology, 20(2):80–92, 2013. doi: 10.1089/cmb.2012.0091.

N. Li and M. Stephens. Modeling linkage disequilibrium and identifying recombination hotspots using single-nucleotide polymorphism data. Genetics, 165(4):2213–2233, 2003. URL https://pubmed.ncbi.nlm.nih.gov/14704198/.

M. Patterson, T. Marschall, N. Pisanti, L. van Iersel, L. Stougie, G. W. Klau, and A. Schönhuth. WhatsHap: Weighted haplotype assembly for future-generation sequencing reads. Journal of Computational Biology, 22(6):498–509, 2015. doi: 10.1089/cmb.2014.0157.

A. Rhie, B. P. Walenz, S. Koren, and A. M. Phillippy. Merqury: reference-free quality, completeness, and phasing assessment for genome assemblies. Genome Biology, 21:245, 2020. doi: 10.1186/s13059-020-02134-9.

J. Wagner et al. Curated variation benchmarks for challenging medically relevant autosomal genes. Nature Biotechnology, 40: 672–680, 2022. doi: 10.1038/s41587-021-01158-1.

