## Supplementary methods and results for "UniPhase: phasing long-read assemblies with population haplotypes"

### UniPhase: supplementary methods and results

#### 1 Sequencing data and unitig weights

Table S1 summarizes the HG002 and HG005 reads. HiFi denotes PacBio high-fidelity reads; SUP refers to the Oxford Nanopore super-accuracy basecalling model. The HG002 ONT FASTQ (`PAW70337.fq.gz`) does not identify the basecaller version. Coverage is read yield divided by 3.1 Gb.

Table S1: Input read yield and length. Source manifests and QC receipts are supplied in `source_data/read_qc/`.

| Dataset | Reads | Yield (Gb) | Nominal depth | Read N50 (bp) |
| --- | ---: | ---: | ---: | ---: |
| HG002 HiFi | 9,031,764 | 150.42 | 48.52 | 17,352 |
| HG002 ONT_standard | 8,346,242 | 153.68 | 49.58 | 29,395 |
| HG005 HiFi | 8,852,338 | 150.67 | 48.60 | 16,984 |
| HG005 ONT_SUP | 12,915,112 | 178.33 | 57.53 | 24,540 |

Child reads were aligned directly to unitigs. At each unitig–site pair, primary read alignments with MAPQ $\geq 20$, canonical bases and base quality $Q \geq 13$ contributed to mean quality $\overline{Q}_{uj}$, counting each read name once per unitig. All eligible bases contribute, not only bases supporting the unitig allele. SNP weights are

$$
\begin{aligned}
w_{uj} &= \max\{0.5, \min[1, e_{uj}\overline{Q}_{uj}/30]\}, \\
e_{uj} &= 0.5 + 0.5\min(b_{uj}/10, 1),
\end{aligned}
\tag{1}
$$

where $b_{uj}$ counts observed variants to the nearer fragment end. Missing or zero-depth support receives weight 0.5. Reference-position checks prevent query-coordinate matches from borrowing support at another locus. Costs use floating-point weights without integer rounding. Reads estimate these weights but are not added as independent fragments alongside their unitigs.

The source revision, patch, build command and phase-set checks for the study's SHAPEIT4 executable are in `source_data/shapeit_rebuild/`.

#### 2 How we evaluated phase

For HG002 we used the GIAB GRCh38 v5.0q benchmark within its published intervals. For HG005 we used SNPs for which the recorded child and parental genotypes matched the alleles and gave an unambiguous inheritance pattern. A missing parental record did not establish phase. M denotes unitig-only phasing, P adds the panel during local inference, and S denotes subsequent SHAPEIT4 scaffolding.

Table S2 counts switches between adjacent SNPs within each method's phase blocks. Table S3 follows the same SNP pairs across methods: a repair requires a wrong call to become correct. If a method no longer connects the two SNPs, the pair is unassessable, not repaired. Removing a SNP also changes which pairs are adjacent. For local Hamming error, we align haplotype labels separately within each block shared by the methods under comparison. Splitting a block can thus lower its Hamming error without changing any allele call.

For comparisons across distance, all methods use the same benchmark pairs, selected as described in the main Methods. The phased HG002 benchmark lacks explicit phase-set (PS) tags, so we treated each chromosome as one truth phase set; where truth PS tags were present, we respected their boundaries. Missing, mismatched, unphased or disconnected endpoints reduce coverage. A pair is correct if the two alleles have the same relative phase as in the benchmark.

Table S2: Switch and Hamming errors within the phase blocks reported by each method.

| Dataset | Arm | SNPs | Pairs | SE | SE (%) | HE | HE (%) |
| --- | --- | ---: | ---: | ---: | ---: | ---: | ---: |
| HG002 HiFi | M | 2,136,231 | 2,127,095 | 418 | 0.0197 | 11,147 | 0.5218 |
| HG002 HiFi | P | 2,136,405 | 2,127,269 | 436 | 0.0205 | 8,181 | 0.3829 |
| HG002 ONT standard | M | 2,132,380 | 2,128,271 | 692 | 0.0325 | 40,500 | 1.8993 |
| HG002 ONT standard | P | 2,132,560 | 2,128,447 | 677 | 0.0318 | 28,104 | 1.3179 |
| HG005 HiFi | M | 344,106 | 338,074 | 53 | 0.0157 | 1,171 | 0.3403 |
| HG005 HiFi | P | 344,119 | 338,086 | 42 | 0.0124 | 921 | 0.2676 |
| HG005 ONT SUP | M | 341,029 | 338,611 | 87 | 0.0257 | 3,540 | 1.0380 |
| HG005 ONT SUP | P | 341,075 | 338,654 | 125 | 0.0369 | 5,583 | 1.6369 |

Table S3: What happened to the same SNP pairs after joint phasing. A repaired pair was still connected and became correct; a lost pair could no longer be evaluated.

| Dataset | Removed | Added | Retained | Lost pairs | Gained pairs | Lost errors |
| --- | ---: | ---: | ---: | ---: | ---: | ---: |
| HG002 HiFi | 49 | 37 | 340 | 3 | 271 | 1 |
| HG002 ONT standard | 133 | 101 | 507 | 9 | 287 | 2 |
| HG005 HiFi | 32 | 21 | 21 | 1 | 17 | 0 |
| HG005 ONT SUP | 53 | 91 | 34 | 3 | 53 | 0 |

#### 2.1 Why the panel changed phase in HG005 ONT SUP

For each of 200 SNP pairs, we reran the full component with each relative phase fixed in turn, keeping the unitig weights, donor pool and scoring markers unchanged. Both orientations were reachable for every pair. In 62 of 91 new errors, the wrong orientation had a lower donor-transition cost but no lower unitig or donor-mismatch cost. The same advantage favored the correct orientation in 28 of 53 repairs. Of the other 56 pairs, 53 gained a correct call and three previously correct pairs became unassessable. For those three, the orientations tied within $10^{-8}$ and the SNPs fell in different output blocks.

#### 2.2 Assembly metrics and parental databases

Yak `trioeval -e` uses parental-specific 31-mers; rates pool raw numerators and denominators across haplotypes. Current HG002 comparisons use shared Illumina HG003/HG004 databases. HG005 parental databases use HG006/NA24694 and HG007/NA24695 PCR-free HiSeq 2500 $2 \times 148$-bp reads from the repositories linked by Cheng et al. (2026). Frozen pools concatenate 600 and 612 FASTQ shards, respectively, without additional trimming or downsampling:

```
yak count -k31 -b37 -t16 -o HG006.k31.yak HG006.selected.fastq.gz
yak count -k31 -b37 -t16 -o HG007.k31.yak HG007.selected.fastq.gz
```

We used yak `0.1-r69-dirty`. The resulting databases were byte-identical to the shared HG005 parental databases.

For Merqury (revision `ed8c3ba`), we used Meryl 1.4.1 to count 21-mers and ran `hapmers.sh` on maternal, paternal and child databases. In HG005, count cutoffs of 3 for each parent and 6 for shared k-mers yielded 24,771,625 paternal and 16,660,906 maternal inherited hap-mers. We used the 100-switch/20-kb settings for phased blocks and a 3.1-Gb haploid genome size for NGx.

#### 2.3 Fragment depth and run time

Active depth counts fragments spanning a SNP between their first and last allele observations, even if they have no call at that SNP. We included SNPs with zero depth. Fragment span is the distance between the first and last observed SNPs, not the full read or unitig length.

Both solvers used identical unitig observations and integer weights in the 88 matched-input checks. For timing, methods ran sequentially in each chromosome job with 32 CPUs and 256 GiB. Read-based WhatsHap used reference-based realignment, mapping quality $\geq 20$ and a depth cap of 15. Its extractor assigned quality 30 in all four chromosome 22 controls. For unitig WhatsHap we used mean-quality weights rounded at scale 1,000 or set all weights to one.

CPU-hours sum user and system time; allocated CPU-hours equal 32 times wall hours. Wall time sums the chromosome runs. Peak memory is the largest command peak. Phasing times include extraction of alleles from aligned reads but exclude assembly, alignment and preparation of the unitig matrix.

Table S4: Final-input phasing-command resources: all 22 autosomes (top) and HG002 HiFi chromosome 22 (bottom). Each method receives 32 CPUs/256 GiB; actual use differs. WH: WhatsHap. Default read weights are constant 30, not raw read base qualities.

| Dataset | Method | Wall (min) | CPU-h | Allocated CPU-h | RSS (GiB) |
| --- | --- | ---: | ---: | ---: | ---: |
| HG002 HiFi | Read WH (default) | 96.49 | 1.5994 | 51.462 | 1.453 |
| HG002 HiFi | Read WH (unit) | 94.28 | 1.5630 | 50.285 | 1.449 |
| HG002 HiFi | Unitig WH (meanQ) | 0.48 | 0.0070 | 0.256 | 0.259 |
| HG002 HiFi | Unitig WH (unit) | 0.42 | 0.0067 | 0.225 | 0.250 |
| HG002 HiFi | Molecular UniPhase | 0.57 | 0.0093 | 0.303 | 0.238 |
| HG002 HiFi | Joint UniPhase | 74.10 | 1.2293 | 39.521 | 10.068 |
| HG002 ONT standard | Read WH (default) | 106.49 | 1.7648 | 56.795 | 1.402 |
| HG002 ONT standard | Read WH (unit) | 106.79 | 1.7703 | 56.956 | 1.400 |
| HG002 ONT standard | Unitig WH (meanQ) | 0.51 | 0.0073 | 0.270 | 0.263 |
| HG002 ONT standard | Unitig WH (unit) | 0.43 | 0.0069 | 0.231 | 0.251 |
| HG002 ONT standard | Molecular UniPhase | 0.60 | 0.0098 | 0.322 | 0.234 |
| HG002 ONT standard | Joint UniPhase | 140.55 | 2.3315 | 74.960 | 4.699 |
| HG005 HiFi | Read WH (default) | 94.50 | 1.5666 | 50.403 | 1.419 |
| HG005 HiFi | Read WH (unit) | 95.61 | 1.5851 | 50.989 | 1.408 |
| HG005 HiFi | Unitig WH (meanQ) | 0.54 | 0.0076 | 0.290 | 0.280 |
| HG005 HiFi | Unitig WH (unit) | 0.46 | 0.0072 | 0.244 | 0.273 |
| HG005 HiFi | Molecular UniPhase | 0.56 | 0.0090 | 0.301 | 0.248 |
| HG005 HiFi | Joint UniPhase | 281.60 | 4.6715 | 150.186 | 138.679 |
| HG005 ONT SUP | Read WH (default) | 120.16 | 1.9929 | 64.085 | 1.572 |
| HG005 ONT SUP | Read WH (unit) | 121.03 | 2.0074 | 64.547 | 1.583 |
| HG005 ONT SUP | Unitig WH (meanQ) | 0.53 | 0.0075 | 0.280 | 0.279 |
| HG005 ONT SUP | Unitig WH (unit) | 0.45 | 0.0070 | 0.238 | 0.267 |
| HG005 ONT SUP | Molecular UniPhase | 0.62 | 0.0101 | 0.333 | 0.244 |
| HG005 ONT SUP | Joint UniPhase | 192.23 | 3.1920 | 102.524 | 6.317 |

| Dataset | Method | Wall (min) | CPU-h | Allocated CPU-h | RSS (GiB) |
| --- | --- | ---: | ---: | ---: | ---: |
| HG002 HiFi | Read WH (default) | 1.53 | 0.0252 | 0.816 | 0.399 |
| HG002 HiFi | Read WH (unit) | 1.34 | 0.0222 | 0.717 | 0.400 |
| HG002 HiFi | Unitig WH (meanQ) | 0.01 | 0.0001 | 0.006 | 0.084 |
| HG002 HiFi | Unitig WH (unit) | 0.01 | 0.0001 | 0.004 | 0.080 |
| HG002 HiFi | Molecular UniPhase | 0.01 | 0.0001 | 0.005 | 0.057 |
| HG002 HiFi | Joint UniPhase | 1.41 | 0.0234 | 0.753 | 1.453 |

Table S5: Matched assembly competitors on four datasets. All 48 diploid assemblies use the same per-dataset parental evaluation databases. PB lengths are H1/H2 in Mb; S denotes population post-hoc. Default read-WhatsHap and unit-weight read-WhatsHap have identical outputs.

| Dataset | Method | +S | SE (%) | HE (%) | PB-N50 | PB-NG50 | Complete (%) |
| --- | --- | --- | ---: | ---: | ---: | ---: | ---: |
| HG002 HiFi | Read WH (default) | No | 0.8903 | 22.4277 | 1.33/1.34 | 1.20/1.21 | 99.804 |
| HG002 HiFi | Read WH (unit) | No | 0.8903 | 22.4277 | 1.33/1.34 | 1.20/1.21 | 99.804 |

| Dataset | Method | +S | SE (%) | HE (%) | PB-N50 | PB-NG50 | Complete (%) |
|---|---|---|---|---|---|---|---|
| HG002 HiFi | Unitig WH (meanQ) | No | 0.8883 | 22.1201 | 1.30/1.35 | 1.19/1.24 | 99.804 |
| HG002 HiFi | Unitig WH (unit) | No | 0.8839 | 22.0555 | 1.30/1.35 | 1.18/1.22 | 99.804 |
| HG002 HiFi | Molecular UniPhase | No | 0.8926 | 22.1775 | 1.31/1.34 | 1.19/1.23 | 99.804 |
| HG002 HiFi | Joint UniPhase | No | 0.8931 | 21.8933 | 1.32/1.33 | 1.21/1.21 | 99.804 |
| HG002 HiFi | Read WH (default) | Yes | 0.8185 | 19.0981 | 5.97/5.86 | 5.84/5.72 | 99.804 |
| HG002 HiFi | Read WH (unit) | Yes | 0.8185 | 19.0981 | 5.97/5.86 | 5.84/5.72 | 99.804 |
| HG002 HiFi | Unitig WH (meanQ) | Yes | 0.8186 | 19.8654 | 5.52/5.77 | 5.25/5.35 | 99.804 |
| HG002 HiFi | Unitig WH (unit) | Yes | 0.8199 | 19.9520 | 5.68/5.36 | 5.27/5.10 | 99.804 |
| HG002 HiFi | Molecular UniPhase | Yes | 0.8186 | 19.8654 | 5.52/5.77 | 5.25/5.35 | 99.804 |
| HG002 HiFi | Joint UniPhase | Yes | 0.8168 | 18.5562 | 5.94/5.67 | 5.48/5.34 | 99.804 |
| HG002 ONT standard | Read WH (default) | No | 1.7946 | 22.5410 | 2.51/2.51 | 2.31/2.28 | 99.805 |
| HG002 ONT standard | Read WH (unit) | No | 1.7946 | 22.5410 | 2.51/2.51 | 2.31/2.28 | 99.805 |
| HG002 ONT standard | Unitig WH (meanQ) | No | 1.7921 | 23.2375 | 2.50/2.35 | 2.28/2.10 | 99.806 |
| HG002 ONT standard | Unitig WH (unit) | No | 1.7986 | 23.3958 | 2.49/2.32 | 2.26/2.06 | 99.806 |
| HG002 ONT standard | Molecular UniPhase | No | 1.7949 | 23.2332 | 2.48/2.44 | 2.24/2.14 | 99.806 |
| HG002 ONT standard | Joint UniPhase | No | 1.7982 | 22.4835 | 2.46/2.45 | 2.29/2.26 | 99.806 |
| HG002 ONT standard | Read WH (default) | Yes | 1.7350 | 20.1236 | 8.38/9.16 | 7.81/9.08 | 99.807 |
| HG002 ONT standard | Read WH (unit) | Yes | 1.7350 | 20.1236 | 8.38/9.16 | 7.81/9.08 | 99.807 |
| HG002 ONT standard | Unitig WH (meanQ) | Yes | 1.7521 | 22.1787 | 6.54/6.70 | 6.27/6.20 | 99.807 |
| HG002 ONT standard | Unitig WH (unit) | Yes | 1.7396 | 20.7462 | 6.82/6.29 | 6.52/6.03 | 99.807 |
| HG002 ONT standard | Molecular UniPhase | Yes | 1.7521 | 22.1787 | 6.54/6.70 | 6.27/6.20 | 99.807 |
| HG002 ONT standard | Joint UniPhase | Yes | 1.7315 | 20.6540 | 7.14/7.58 | 6.84/7.22 | 99.807 |
| HG005 HiFi | Read WH (default) | No | 0.5873 | 21.1009 | 0.99/0.98 | 0.87/0.85 | 99.398 |
| HG005 HiFi | Read WH (unit) | No | 0.5873 | 21.1009 | 0.99/0.98 | 0.87/0.85 | 99.398 |
| HG005 HiFi | Unitig WH (meanQ) | No | 0.6036 | 22.3420 | 0.98/0.98 | 0.87/0.86 | 99.398 |
| HG005 HiFi | Unitig WH (unit) | No | 0.6050 | 22.1368 | 0.98/0.98 | 0.86/0.85 | 99.398 |
| HG005 HiFi | Molecular UniPhase | No | 0.6042 | 22.3067 | 0.98/0.98 | 0.87/0.86 | 99.398 |
| HG005 HiFi | Joint UniPhase | No | 0.6050 | 22.3889 | 1.00/0.97 | 0.88/0.85 | 99.398 |
| HG005 HiFi | Read WH (default) | Yes | 0.4328 | 18.7303 | 3.69/3.62 | 3.49/3.41 | 99.398 |
| HG005 HiFi | Read WH (unit) | Yes | 0.4328 | 18.7303 | 3.69/3.62 | 3.49/3.41 | 99.398 |
| HG005 HiFi | Unitig WH (meanQ) | Yes | 0.4269 | 19.3485 | 3.62/3.62 | 3.40/3.39 | 99.398 |
| HG005 HiFi | Unitig WH (unit) | Yes | 0.4275 | 19.3344 | 3.73/3.62 | 3.59/3.48 | 99.398 |
| HG005 HiFi | Molecular UniPhase | Yes | 0.4269 | 19.3485 | 3.62/3.62 | 3.40/3.39 | 99.398 |
| HG005 HiFi | Joint UniPhase | Yes | 0.4300 | 19.1134 | 3.66/3.69 | 3.52/3.51 | 99.398 |
| HG005 ONT SUP | Read WH (default) | No | 1.1875 | 21.2513 | 2.83/2.66 | 2.61/2.42 | 99.391 |
| HG005 ONT SUP | Read WH (unit) | No | 1.1875 | 21.2513 | 2.83/2.66 | 2.61/2.42 | 99.391 |
| HG005 ONT SUP | Unitig WH (meanQ) | No | 1.1597 | 20.8884 | 2.61/2.59 | 2.43/2.39 | 99.392 |
| HG005 ONT SUP | Unitig WH (unit) | No | 1.1674 | 21.2345 | 2.65/2.59 | 2.44/2.34 | 99.392 |
| HG005 ONT SUP | Molecular UniPhase | No | 1.1608 | 20.8399 | 2.65/2.58 | 2.45/2.37 | 99.392 |
| HG005 ONT SUP | Joint UniPhase | No | 1.1594 | 21.3039 | 2.66/2.60 | 2.42/2.38 | 99.392 |
| HG005 ONT SUP | Read WH (default) | Yes | 1.1408 | 19.8854 | 8.44/7.96 | 7.87/7.69 | 99.392 |
| HG005 ONT SUP | Read WH (unit) | Yes | 1.1408 | 19.8854 | 8.44/7.96 | 7.87/7.69 | 99.392 |
| HG005 ONT SUP | Unitig WH (meanQ) | Yes | 1.1412 | 18.5944 | 6.87/7.17 | 6.66/6.66 | 99.393 |
| HG005 ONT SUP | Unitig WH (unit) | Yes | 1.1419 | 19.0811 | 6.51/6.49 | 6.19/6.17 | 99.393 |
| HG005 ONT SUP | Molecular UniPhase | Yes | 1.1419 | 18.8735 | 6.97/7.17 | 6.75/6.65 | 99.393 |
| HG005 ONT SUP | Joint UniPhase | Yes | 1.1498 | 19.6414 | 6.72/6.61 | 6.61/6.21 | 99.393 |

Common-refined SNP comparison of molecular UniPhase and default read-WhatsHap, before post-hoc:

| Dataset | Method | SNPs | Pairs | SE | SE (%) | HE | HE (%) |
|---|---|---|---|---|---|---|---|
| HG002 HiFi | Molecular | 2,135,561 | 2,126,113 | 374 | 0.0176 | 8,406 | 0.3936 |
| HG002 HiFi | Read WH | 2,135,561 | 2,126,113 | 1,465 | 0.0689 | 4,193 | 0.1963 |
| HG002 ONT standard | Molecular | 2,131,815 | 2,127,496 | 648 | 0.0305 | 36,231 | 1.6995 |
| HG002 ONT standard | Read WH | 2,131,815 | 2,127,496 | 2,248 | 0.1057 | 11,394 | 0.5345 |
| HG005 HiFi | Molecular | 344,061 | 337,896 | 45 | 0.0133 | 772 | 0.2244 |
| HG005 HiFi | Read WH | 344,061 | 337,896 | 31 | 0.0092 | 898 | 0.2610 |
| HG005 ONT SUP | Molecular | 341,006 | 338,451 | 77 | 0.0228 | 2,724 | 0.7988 |
| HG005 ONT SUP | Read WH | 341,006 | 338,451 | 27 | 0.0080 | 1,777 | 0.5211 |

### 3 When to report relative phase

We held the minimum-cost joint path, donor pool and costs fixed and changed the rule for declaring relative phase. The alternative donor-summed rule changes which SNPs share a PS; it differs from the public minimum-cost relative-confidence rule. Table S6 gives paired SNP results.

With post-hoc scaffolding, changing from the original rule to donor-summed confidence changed assembly Hamming error from 18.56% to 19.45% (HG002 HiFi), 20.65% to 19.46% (HG002 ONT), 19.11% to 19.64% (HG005 HiFi) and 19.64% to 19.88% (HG005 ONT SUP).

Table S6: All-autosome variant results. Molecular and pre-hoc comparisons use pairwise common refined phase sets; comparisons after post-hoc use the chromosome-output frame. SNP and pair denominators match within each comparison, not across comparisons. HG005 uses its Mendelian-informative subset.

| Dataset | Post-hoc | Comparison | Output | SNPs | Pairs | SE | HE | SE (%) | HE (%) |
|---|---|---|---|---:|---:|---:|---:|---:|---:|
| HG002 HiFi | Without | Molecular | Molecular | 2,136,219 | 2,126,989 | 375 | 4,415 | 0.01763 | 0.20667 |
| HG002 HiFi | Without | Molecular | Relative | 2,136,219 | 2,126,989 | 368 | 3,562 | 0.01730 | 0.16674 |
| HG002 HiFi | Without | Joint MAP | MAP | 2,136,388 | 2,127,158 | 397 | 3,580 | 0.01866 | 0.16757 |
| HG002 HiFi | Without | Joint MAP | Relative | 2,136,388 | 2,127,158 | 397 | 3,580 | 0.01866 | 0.16757 |
| HG002 HiFi | With | Molecular | Molecular | 2,000,925 | 2,000,903 | 1,349 | 841,174 | 0.06742 | 42.03926 |
| HG002 HiFi | With | Molecular | Relative | 2,000,925 | 2,000,903 | 1,339 | 839,949 | 0.06692 | 41.97804 |
| HG002 HiFi | With | Joint MAP | MAP | 2,000,925 | 2,000,903 | 1,334 | 811,316 | 0.06667 | 40.54705 |
| HG002 HiFi | With | Joint MAP | Relative | 2,000,925 | 2,000,903 | 1,339 | 839,949 | 0.06692 | 41.97804 |
| HG002 ONT standard | Without | Molecular | Molecular | 2,132,357 | 2,128,016 | 571 | 9,256 | 0.02683 | 0.43407 |
| HG002 ONT standard | Without | Molecular | Relative | 2,132,357 | 2,128,016 | 556 | 8,725 | 0.02613 | 0.40917 |
| HG002 ONT standard | Without | Joint MAP | MAP | 2,132,530 | 2,128,187 | 569 | 8,546 | 0.02674 | 0.40074 |
| HG002 ONT standard | Without | Joint MAP | Relative | 2,132,530 | 2,128,187 | 569 | 8,546 | 0.02674 | 0.40074 |
| HG002 ONT standard | With | Molecular | Molecular | 2,001,668 | 2,001,646 | 1,037 | 862,565 | 0.05181 | 43.09231 |
| HG002 ONT standard | With | Molecular | Relative | 2,001,668 | 2,001,646 | 920 | 794,254 | 0.04596 | 39.67961 |
| HG002 ONT standard | With | Joint MAP | MAP | 2,001,668 | 2,001,646 | 1,020 | 830,276 | 0.05096 | 41.47921 |
| HG002 ONT standard | With | Joint MAP | Relative | 2,001,668 | 2,001,646 | 920 | 794,254 | 0.04596 | 39.67961 |
| HG005 HiFi | Without | Molecular | Molecular | 344,094 | 338,016 | 26 | 534 | 0.00769 | 0.15519 |
| HG005 HiFi | Without | Molecular | Relative | 344,094 | 338,016 | 22 | 467 | 0.00651 | 0.13572 |
| HG005 HiFi | Without | Joint MAP | MAP | 344,107 | 338,029 | 22 | 480 | 0.00651 | 0.13949 |
| HG005 HiFi | Without | Joint MAP | Relative | 344,107 | 338,029 | 22 | 480 | 0.00651 | 0.13949 |
| HG005 HiFi | With | Molecular | Molecular | 330,730 | 330,708 | 1,183 | 144,769 | 0.35772 | 43.77256 |
| HG005 HiFi | With | Molecular | Relative | 330,730 | 330,708 | 1,146 | 147,003 | 0.34653 | 44.44804 |
| HG005 HiFi | With | Joint MAP | MAP | 330,730 | 330,708 | 1,184 | 147,286 | 0.35802 | 44.53361 |
| HG005 HiFi | With | Joint MAP | Relative | 330,730 | 330,708 | 1,146 | 147,003 | 0.34653 | 44.44804 |
| HG005 ONT SUP | Without | Molecular | Molecular | 341,012 | 338,477 | 45 | 1,927 | 0.01329 | 0.56508 |
| HG005 ONT SUP | Without | Molecular | Relative | 341,012 | 338,477 | 38 | 1,540 | 0.01123 | 0.45160 |
| HG005 ONT SUP | Without | Joint MAP | MAP | 341,058 | 338,521 | 38 | 1,540 | 0.01123 | 0.45154 |
| HG005 ONT SUP | Without | Joint MAP | Relative | 341,058 | 338,521 | 38 | 1,540 | 0.01123 | 0.45154 |
| HG005 ONT SUP | With | Molecular | Molecular | 328,437 | 328,415 | 556 | 135,018 | 0.16930 | 41.10925 |
| HG005 ONT SUP | With | Molecular | Relative | 328,437 | 328,415 | 520 | 134,737 | 0.15834 | 41.02370 |
| HG005 ONT SUP | With | Joint MAP | MAP | 328,437 | 328,415 | 611 | 139,381 | 0.18605 | 42.43767 |
| HG005 ONT SUP | With | Joint MAP | Relative | 328,437 | 328,415 | 520 | 134,737 | 0.15834 | 41.02370 |

### 4 Medically relevant genes

Variant analyses include all 273 GRCh38 CMRG v1.00 genes (Wagner et al., 2022); genes without evaluable pairs remain in the source tables. Hamming orientation is minimized within gene-local blocks. Post-hoc outputs use the chromosome phase frame. Overlapping genes can count a marker more than once. The HG002 ONT own-scope switch count fell from six to one after post-hoc, with five erroneous input pairs losing assessability. HG005 ONT SUP introduced an incorrect connection at LMF1.

The neighboring-gene intervals in the main figure include intergenic SNPs. Each constituent block had correct internal phase before scaffolding; the new calls concern phase across blocks. The per-gene table, including loci without evaluable pairs, is `source_data/medical_genes_all_273.tsv`.

Table S7: Gene-local molecular versus joint pre-hoc results on common refined phase sets. Genes counts loci with at least one evaluable pair. SE uses pairs; HE uses SNPs. Overlapping genes can count the same SNP more than once.

| Dataset | Arm | Genes | SNPs | Pairs | SE | SE (%) | HE | HE (%) |
|---|---|---:|---:|---:|---:|---:|---:|---:|
| HG002 HiFi | M | 202 | 9,686 | 9,472 | 1 | 0.0106 | 1 | 0.0103 |
| HG002 HiFi | P | 202 | 9,686 | 9,472 | 1 | 0.0106 | 1 | 0.0103 |
| HG002 ONT standard | M | 218 | 10,370 | 10,147 | 6 | 0.0591 | 4 | 0.0386 |
| HG002 ONT standard | P | 218 | 10,370 | 10,147 | 5 | 0.0493 | 3 | 0.0289 |
| HG005 HiFi | M | 87 | 1,531 | 1,442 | 0 | 0.0000 | 0 | 0.0000 |
| HG005 HiFi | P | 87 | 1,531 | 1,442 | 0 | 0.0000 | 0 | 0.0000 |
| HG005 ONT SUP | M | 83 | 1,494 | 1,411 | 0 | 0.0000 | 0 | 0.0000 |
| HG005 ONT SUP | P | 83 | 1,494 | 1,411 | 0 | 0.0000 | 0 | 0.0000 |

Table S8: Gene-local post-hoc comparisons. SE counts switch errors on common SNP pairs; HE counts Hamming errors on common SNPs. New C/W counts correct/wrong pairs assessable only after scaffolding, among within-gene pairs adjacent in either output. Cross-block is the subset of new correct pairs spanning an input phase-block boundary. Lost pairs were assessable only before scaffolding. Lost errors are erroneous fixed-input pairs that became unassessable.

| Dataset | Before/after | SNPs | Pairs | SE | HE | New C/W | Cross-block | Lost pairs | Lost errors |
|---|---|---:|---:|---:|---:|---:|---:|---:|---:|
| HG002 HiFi | M/M+S | 8,755 | 8,549 | 1/1 | 1/1 | 27/0 | 15 | 1,372 | 0 |
| HG002 HiFi | P/P+S | 8,756 | 8,550 | 1/1 | 1/1 | 26/0 | 15 | 1,372 | 0 |
| HG002 ONT standard | M/M+S | 9,407 | 9,190 | 1/1 | 1/1 | 18/0 | 7 | 1,436 | 5 |
| HG002 ONT standard | P/P+S | 9,408 | 9,191 | 0/0 | 0/0 | 17/0 | 7 | 1,436 | 5 |
| HG005 HiFi | M/M+S | 1,430 | 1,343 | 0/0 | 0/0 | 17/0 | 3 | 162 | 0 |
| HG005 HiFi | P/P+S | 1,430 | 1,343 | 0/0 | 0/0 | 17/0 | 3 | 162 | 0 |
| HG005 ONT SUP | M/M+S | 1,395 | 1,314 | 0/0 | 0/0 | 33/1 | 1 | 158 | 0 |
| HG005 ONT SUP | P/P+S | 1,395 | 1,314 | 0/0 | 0/0 | 33/1 | 1 | 158 | 0 |

Assembly analyses compare hifiasm dual with P+S at Q100 v1.1 parental gene coordinates. Each paired locus requires a unique near-complete alignment per parental copy, at least 20 informative pairs per copy and at least 90% retained marker support. These rules retained 18 HiFi and 13 ONT genes. The complete 546-row table includes unresolved copies.

Table S9: Gene-local assembly eligibility and yak counts. D: dual; P+S: pre-hoc plus post-hoc. Paired counts measure k-mer transitions and minority parental markers.

| Dataset | Paired | Low support | Unresolved | SE D/P+S | HE D/P+S | Pairs D/P+S |
|---|---:|---:|---:|---:|---:|---:|
| HG002 HiFi | 18 | 70 | 185 | 89/85 | 393/73 | 2,885/2,880 |
| HG002 ONT standard | 13 | 77 | 183 | 81/81 | 81/81 | 2,023/2,023 |

### 5 Assembly phase and continuity

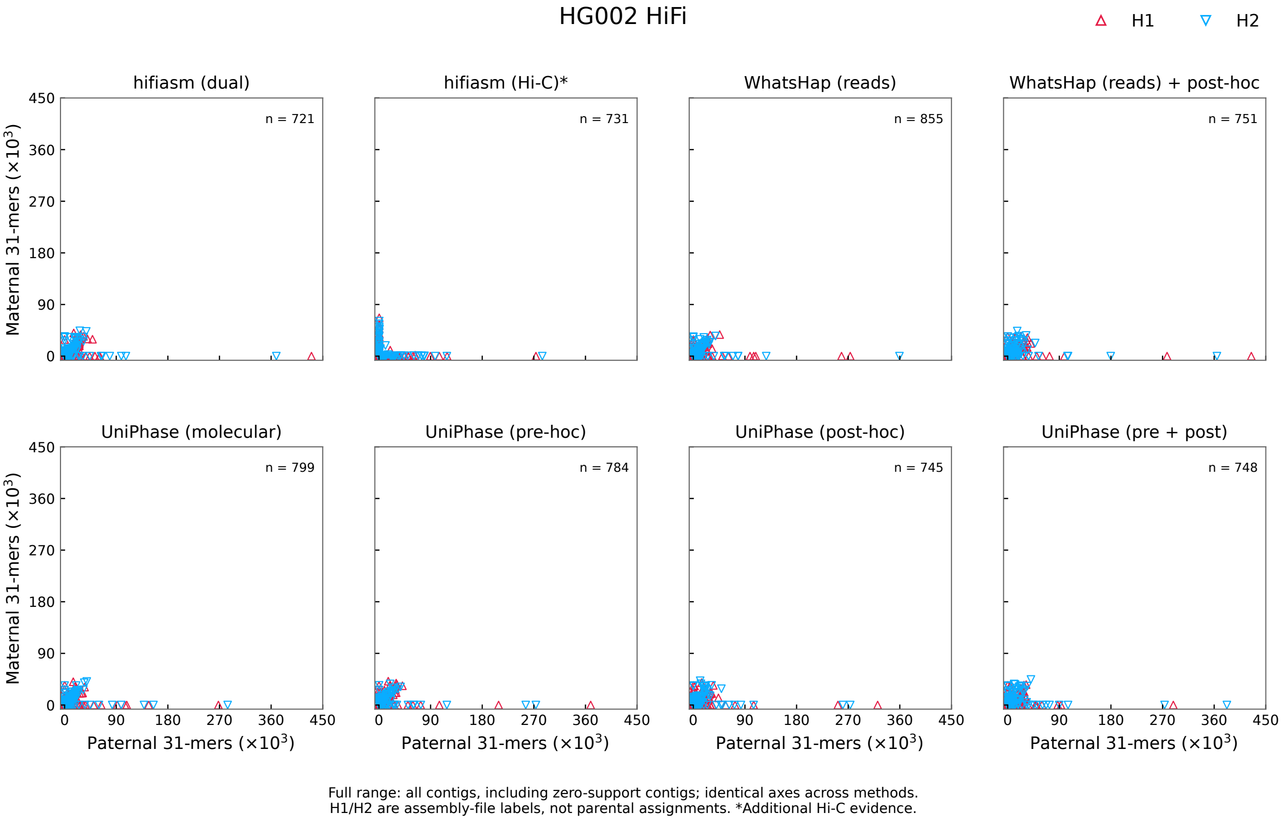


Figure S1: Full-range parental 31-mer counts for the HG002 HiFi contigs in main Figure 2, including points outside its displayed range. Identical linear axes include all contigs, including those without parental markers. Equal-sized hollow triangles denote H1 (red/up) and H2 (blue/down), using shared Illumina parental databases. H1/H2 identify assembly files. The Hi-C control uses additional Hi-C reads.

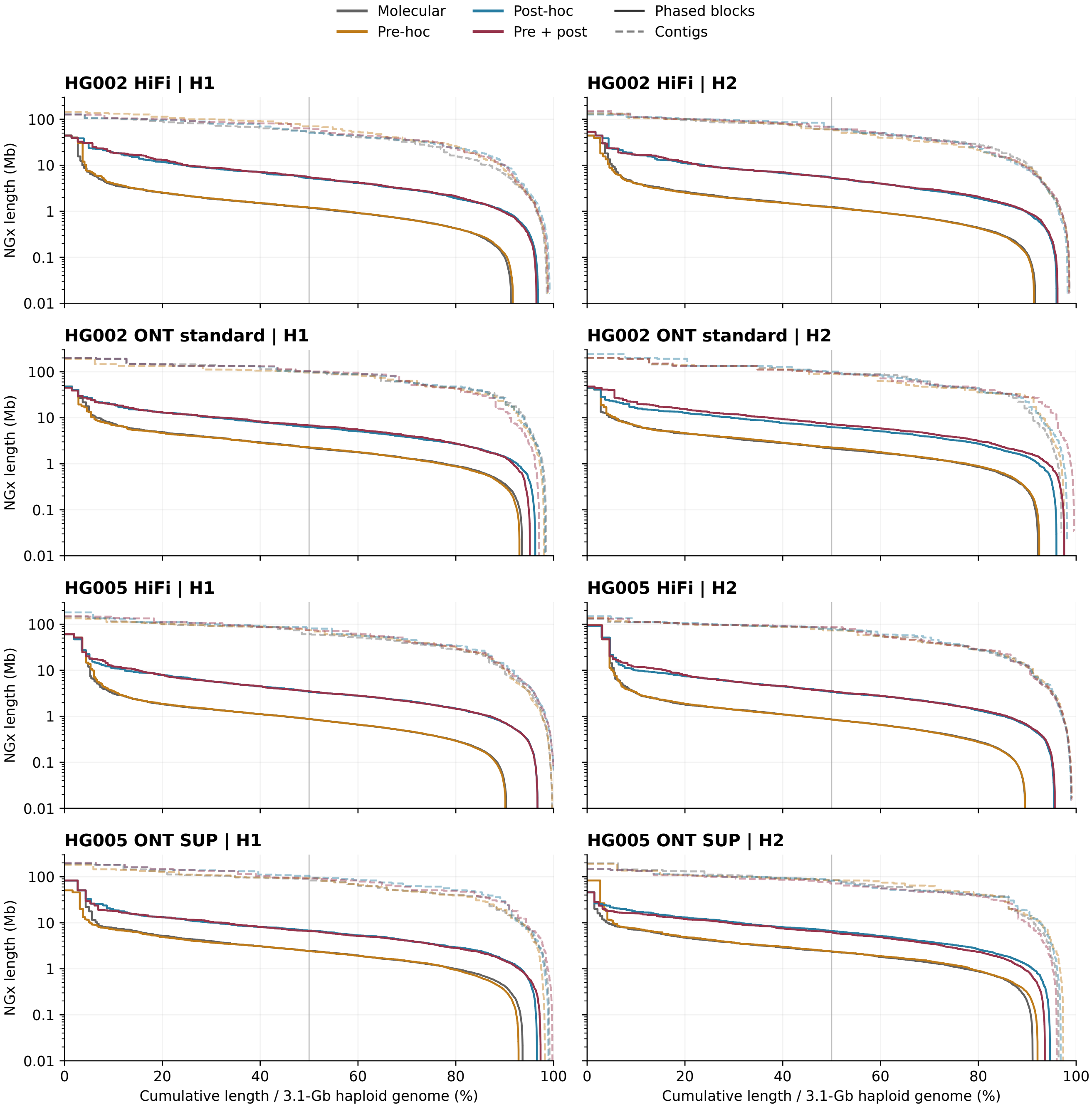


Figure S2: Assembly phased-block NGx (solid) and contig NGx (dashed) for all four datasets, including HG005 HiFi. Curves use all lengths and a 3.1-Gb haploid denominator and stop at the supported cumulative length.

### 6 Workflow costs

Both HG002 HiFi workflows start with the same assembly and dipcall targets. The unitig workflow also needs unitig-to-reference and read-to-unitig alignments and allele support extraction. The read workflow needs read-to-reference alignment, as do both routes to guided assembly. We counted each stage once, including construction of reused hifiasm caches. Downloads, reusable reference indices, evaluation and queue time are excluded.

The initial assembly used 64 CPUs and 256 GiB; later jobs used 32 CPUs with stage-specific memory requests. Table S10 reconstructs the earlier workflow. Table S4 measures phasing with the final version.

Table S10: HG002 HiFi workflow CPU accounting over all 22 autosomes. “To VCF” includes input preparation and molecular or pre-hoc phasing; “To assembly+S” additionally includes post-hoc, read assignment and guided assembly. All unitig controls use common fragment selection. These measured stage totals reconstruct the earlier implementation; allocations were not homogeneous across stages.

| Method | Weights | Phasing CPU-h | To VCF CPU-h | To assembly+S CPU-h |
| --- | --- | ---: | ---: | ---: |
| WhatsHap reads | Unit | 1.6419 | 168.98 | 171.43 |
| WhatsHap reads | Quality | 1.6508 | 168.99 | 171.32 |
| WhatsHap unitigs | Unit | 0.0072 | 171.00 | 193.29 |
| WhatsHap unitigs | Quality | 0.0077 | 171.01 | 193.36 |
| UniPhase molecular | Unit | 0.0086 | 171.00 | 193.53 |
| UniPhase molecular | Quality | 0.0095 | 171.00 | 193.38 |
| UniPhase pre-hoc | Unit | 1.3721 | 172.99 | 195.52 |
| UniPhase pre-hoc | Quality | 1.2925 | 172.91 | 195.22 |

#### References


H. Cheng, H. Qu, S. McKenzie, K. R. Lawrence, R. Windsor, M. Vella, P. J. Park, and H. Li. Efficient near-telomere-to-telomere assembly of nanopore simplex reads. *Nature*, 655:166–173, 2026. doi: 10.1038/s41586-026-10105-6.

J. Wagner et al. Curated variation benchmarks for challenging medically relevant autosomal genes. *Nature Biotechnology*, 40:672–680, 2022. doi: 10.1038/s41587-021-01158-1.
